# ab1tools: a command-line toolkit and web app bridging sequencing data and Sanger chromatogram (AB1) files

**DOI:** 10.64898/2026.12.17.773724

**Authors:** Qinghui Li, Libin Huang, Kiran Adhikari, Feng Qian

**Affiliations:** Shanghai ImmunoBiotech Co., Ltd., Shanghai 200000, China; AmpSeq LLC, Gaithersburg, MD 20879, USA

## Abstract

**Motivation:** Sanger chromatograms (AB1 files) remain the form in which many laboratories inspect sequence variants, and mature viewers exist for them. Tools exist to read and analyse AB1 files, but to our knowledge none writes them or builds them from next-generation sequencing (NGS) reads, so results from amplicon sequencing cannot be reviewed in the same software.

**Results:** ab1tools is a command-line toolkit, with a web app for single files, that writes, reads, plots, converts, compares, trims and extracts AB1 files, and generates idealised chromatograms from aligned reads or sequences, with allele fractions shown as proportional peak heights. Such a trace is a view of the same reads, not an independent confirmation. Mixed positions are reported from the read pileup: in public Nanopore 16S reads of two strains with known rRNA operon sequences, all 13 positions at which the operon copies differ were detected, although in one strain only 8 of the 25 reported positions corresponded to a known difference. Two trace-based callers are included at an early stage. SDVC (signal deconvolution-based variant calling; beta) calls substitutions from peak heights. On public Sanger traces of clonal cell lines with known genotypes it found all 8 heterozygous knock-in variants, but without a control it also made 145 other calls per 1,000 bases; called against a wild-type control read from the same experiment it found 7 of the 7 that had a control, called none of 17 wild-type sites and made 17 other calls per 1,000 bases over whole reads and 1.9 in the read core (2.3 on 42 further traces of other loci). A threshold on the basecaller’s quality values located the same sites with fewer false flags. Variants at low allele fraction were tested only on simulated traces. An experimental indel-sizing pipeline that includes a cepstrum-based estimator recovered a known 7-bp deletion in one real sample but also reports indels where none is known. AB1 files from seven Sanger sources were read and processed.

Availability: https://github.com/snailQH/ab1tools (Python, MIT); pip install ab1tools; Docker: snailqh/ab1tools; web app: https://snailqh.github.io/ab1tools/app/ (mirror for Asia: https://nextseq.cn/en/tools/ab1tools); documentation: https://snailqh.github.io/ab1tools/; archived at https://doi.org/10.5281/zenodo.24965629.

## 1 Introduction

Sanger sequencing remains fundamental to molecular biology (Sanger et al., 1977). Its chromatogram output (.ab1) provides intuitive visual variant representation. BAM, VCF and BED files each have a general-purpose command-line toolkit: samtools (Li et al., 2009), bcftools (Danecek et al., 2021) and bedtools (Quinlan and Hall, 2010). For AB1, command-line tools read and analyse traces, notably Tracy (Rausch et al., 2020), and the SCF and ZTR trace formats are written by the Staden io_lib tools (Dear and Staden, 1992; Bonfield and Staden, 2002), but to our knowledge no tool writes the AB1 (ABIF) container or builds it from sequencing reads.

Existing tools each address part of the task. Biopython (Cock et al., 2009) reads but does not write AB1. TIDE (Brinkman et al., 2014) and ICE (Conant et al., 2022) quantify genome editing outcomes against a control trace; EditR (Kluesner et al., 2018) quantifies base edits from a single trace; DECODR (Bloh et al., 2021) deconvolves complex repair outcomes. Tracy performs basecalling, alignment, assembly and decomposition of heterozygous indels and reports variants against a reference. PolyPhred detects heterozygous substitutions (Nickerson et al., 1997; Stephens et al., 2006) and indels (Bhangale et al., 2006), and Poly Peak Parser (Hill et al., 2014) separates alleles using a reference (features: Supplementary Table S8). To our knowledge, no tool generates AB1 files from NGS data.

Here we present ab1tools, which (1) provides file operations for AB1, including writing; (2) generates chromatograms from aligned reads and reports mixed positions from the read pileup; and (3) includes two trace-based callers at an early stage, one for substitutions (beta) and one for indels (experimental). We state what each has and has not been tested on.

## 2 Methods

### 2.1 Architecture

ab1tools provides twelve subcommands (Figure 1): generation (from-seq, single, batch), pileup-based mixed-site detection with targeted plots (smart), plotting (plot-ab1), trace-based calling (call), and inspection and processing (view, stats, convert, compare, trim, extract). The convert subcommand writes the base calls of any AB1 file as FASTA or FASTQ, the latter with the quality values stored in the file, and the traces as JSON or CSV; trim, extract and stats use the stored quality values as well. Table 1 relates them to established toolkits. Implementation: Python ≥3.10, pysam (Li et al., 2009), NumPy (Harris et al., 2020), Matplotlib (Hunter, 2007), Biopython. The package has 153 automated tests (Supplementary Table S9). On one core of an x86-64 Linux server, generating an AB1 for a 10,000-base sequence takes about 1 s without plots and SDVC calling about 5 s. For single small files there is also a web app, AB1 Tools (https://snailqh.github.io/ab1tools/app/; Figure 1D): the same package runs inside the browser through Pyodide (https://pyodide.org), so that conversion between AB1, FASTA, FASTQ and GenBank and plotting of a chromatogram need no installation and the file is not uploaded. The web app is a folder of static files and can be hosted on any web server.

**Figure 1.**
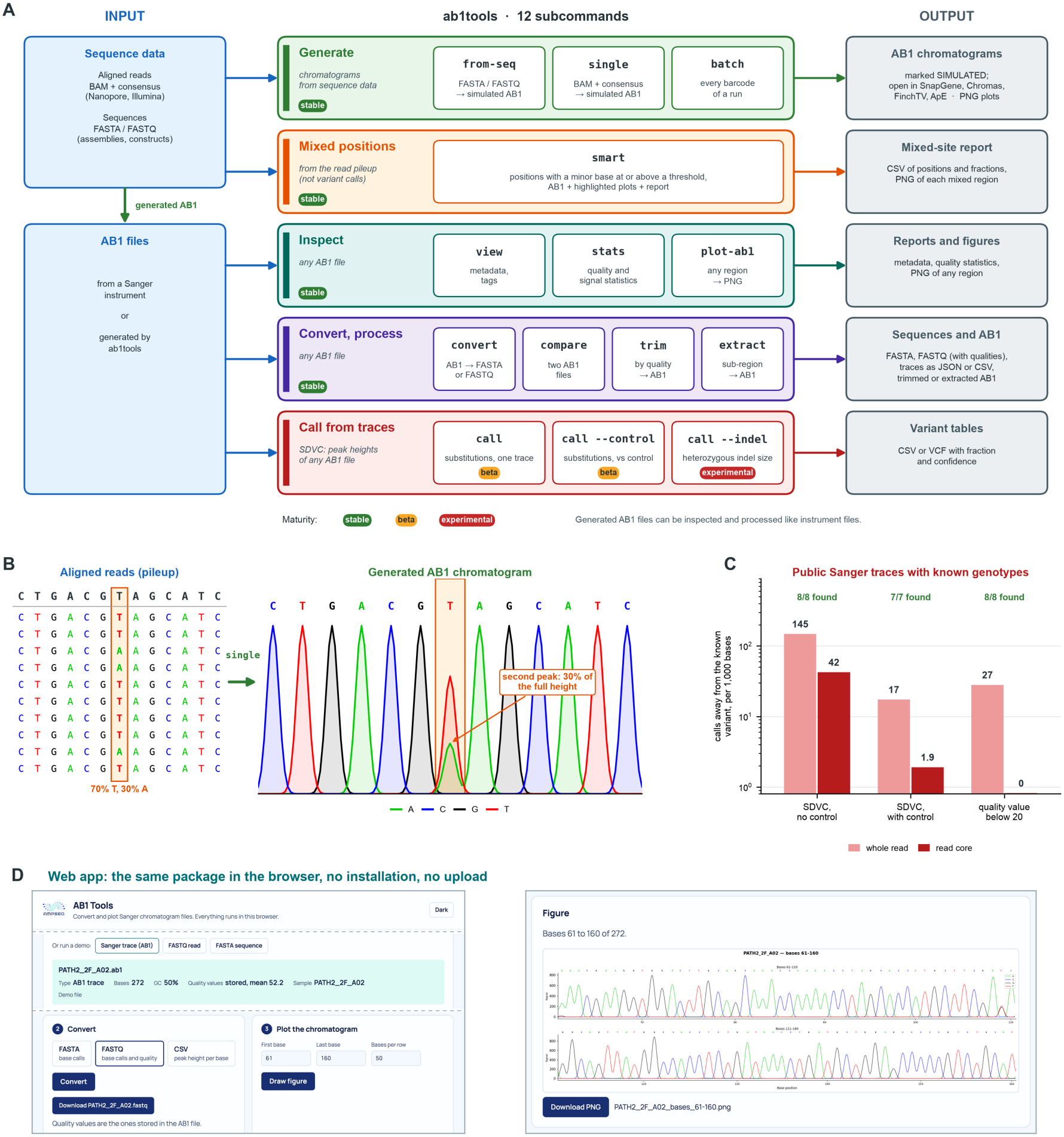
ab1tools at a glance. (A) Inputs, the five groups of subcommands with their maturity, and outputs. (B) A read pileup in which 30% of reads carry a second base, and the chromatogram generated from it, with the second peak at 30% of the height. (C) The trace-based substitution caller SDVC (beta) on public Sanger traces of clonal cell lines with known genotypes: false calls per 1,000 bases (log scale) and heterozygous variants found, without and with a control read, over whole reads and in the read core (without the first 60 and last 30 bases). (D) The web app with its built-in Sanger demo trace: file summary, conversion and plot settings, and the chromatogram drawn in the browser (parts of a screenshot; whole page in Supplementary Figure S3).

**Table 1.**
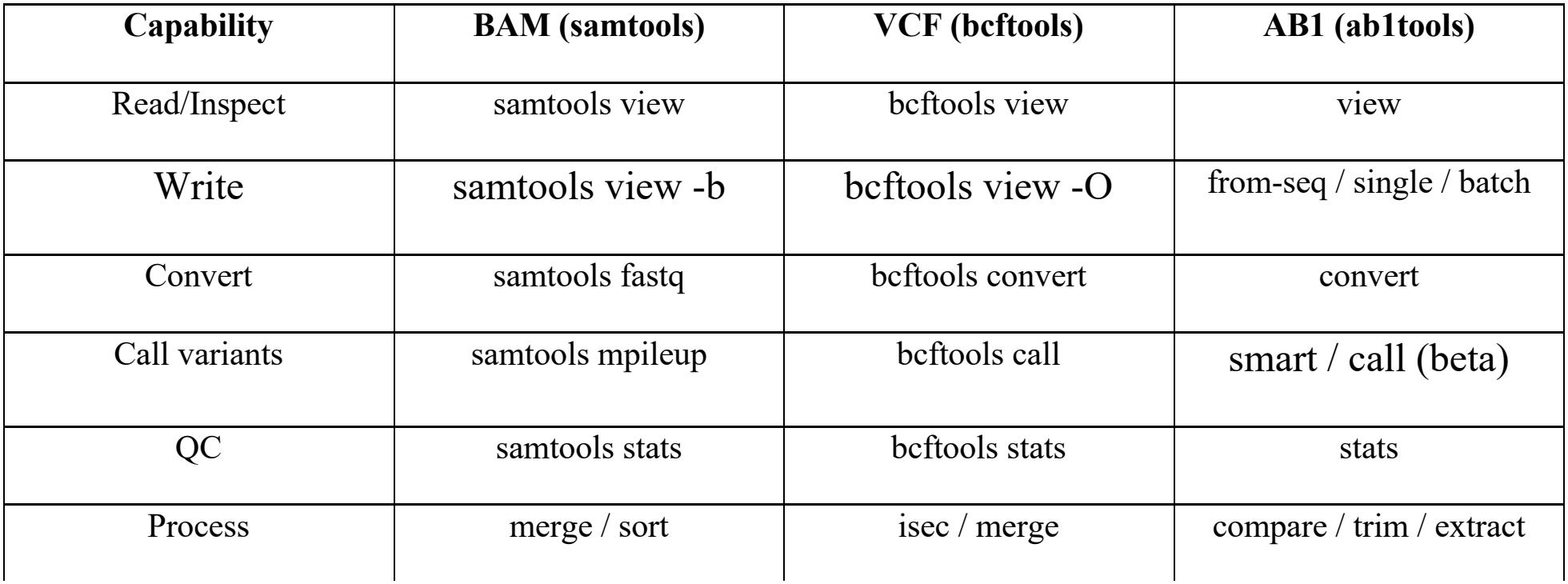
Ecosystem comparison.

| **Capability** | **BAM (samtools)** | **VCF (bcftools)** | **AB1 (ab1tools)** |
|---|---|---|---|
| Read/Inspect | samtools view | bcftools view | view |
| Write | samtools view -b | bcftools view -O | from-seq / single / batch |
| Convert | samtools fastq | bcftools convert | convert |
| Call variants | samtools mpileup | bcftools call | smart / call (beta) |
| QC | samtools stats | bcftools stats | stats |
| Process | merge / sort | isec / merge | compare / trim / extract |

### 2.2 Signal simulation

Chromatograms are modelled as four-channel signals:

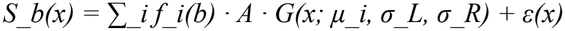

where S_b(x) is the signal of base b at trace point x, f_i(b) the fraction of base b at position i, A the peak amplitude (1024) and G an asymmetric bi-Gaussian centred on the peak position μ_i with left and right widths σ_L and σ_R (not an exponentially modified Gaussian; Grushka, 1972). Optional features are peak asymmetry, dye-specific amplitude scaling (Ju et al., 1995), spectral crosstalk (Huang et al., 1992), baseline drift, smoothing, a first-order tail from each sample to the next (option --phasing), exponential signal decay, and white Gaussian noise ε, whose standard deviation is written σ below, with a fixed default seed. The model is idealised: peaks are evenly spaced (10 trace points) and of equal height before dye scaling, and noise is uncorrelated and clipped at zero. Base calls and peak positions written to the file are taken from the input frequencies, not re-called from the trace. Quality values, on the phred scale (Ewing et al., 1998), are derived from the major-allele frequency and ignore read depth; positions without coverage take the consensus base. Insertions and deletions in reads are not represented. Generated files are marked as simulated in the sample name, the mobility-file name and the comment.

### 2.3 SNP detection: two approaches

**Mixed positions from the read pileup (smart mode). Positions whose minor base reaches a set fraction of the reads (default 5%) are reported, with plots of the surrounding trace. These are read frequencies, not variant calls. Throughout, the allele fraction of a mixed position is the fraction of reads, or of trace signal, carrying the minor base; SNP denotes a single-base substitution.**

#### SDVC (call mode)

SDVC (signal deconvolution-based variant calling) is the trace-based substitution caller introduced in this work. Peak heights are read in each channel at the called peak positions, a baseline (5th percentile of the channel over ±10 peak spacings; cf. Komsta, 2011) is subtracted, and heights are normalised to per-base fractions. A position is called when the minor fraction reaches a threshold (default 5%) that rises with the trace’s noise floor. A confidence score multiplies the margin over the threshold by the minor peak height relative to noise; it is raised by 20% when two neighbouring positions are also called and halved for isolated calls below 0.3. With a control read of the same amplicon and strand (control-enhanced calling), fractions are estimated in both reads, the reads are aligned by their base calls, and a position is called when the sample carries a base at a fraction at least 10 percentage points above the control’s; secondary peaks that recur in both reads cancel. Comparing a sample trace with reference traces at the same position is an established principle, used by PolyPhred (Nickerson et al., 1997), novoSNP (Weckx et al., 2005), Mutation Surveyor (Minton et al., 2011), TIDE (Brinkman et al., 2014), ICE (Conant et al., 2022) and Tracy (Rausch et al., 2020); features of these and related tools are listed in Supplementary Table S8. SDVC applies it to per-base fractions after aligning the base calls, with one control and a fixed margin, and has no per-position noise model. A control is refused if less than 70% of the shorter read can be aligned, and the confidence in this mode runs from 0 at the margin towards 1 for large differences. In both modes, VCF output marks calls with a confidence of at least 0.5 as PASS. The automated tests of the callers and of the other functions are listed in Supplementary Table S9.

**File operations. The trim subcommand keeps the segment selected by the modified Mott algorithm used by phred (Ewing et al., 1998), with a quality threshold of 20 by default. trim, extract, stats and conversion to FASTQ use the quality values stored in the file; an estimate from peak heights is used only for a file without them.**

### 2.4 Indel detection: multi-method pipeline

Heterozygous indels put the two alleles out of phase downstream of the indel, giving overlapping shifted traces. The experimental pipeline has three stages:

- Stage 1 (Break point detection): Entropy change-point analysis identifies the position where the 4-channel signal transitions from single-allele to mixed-allele patterns.
- Stage 2 (Size estimation via three parallel methods):
- (a) Cepstral analysis: The power cepstrum of the downstream mixed signal reveals the shift as a peak at the “quefrency” corresponding to the indel size. The approach comes from echo detection (Bogert et al., 1963); we are not aware of its earlier use on chromatograms.
- (b) Sequence alignment: Secondary (non-dominant) bases are extracted at each downstream position and aligned against shifted copies of the reference calls. The shift with most matches determines both size and direction; this is the established principle of Poly Peak Parser (Hill et al., 2014) and Tracy (Rausch et al., 2020).
- (c) Trace decomposition: The downstream signal is modelled as a weighted mixture of the reference trace and a shifted copy, scored by Pearson correlation.
- Stage 3 (Consensus): The indel size is the mode of the three estimates; direction is determined by sequence alignment (the only direction-aware method). Confidence reflects method agreement and aberrant signal strength. The three estimators work on the same downstream signal and are not independent.

### 2.5 Evaluation data

Simulated benchmark. Each replicate was a random 300-base sequence with one mixed position at a random site and with a random minor base, so that all flanking contexts occur. Traces were generated with white noise of standard deviation σ = 0, 5, 10 or 20 trace units and an independent seed per replicate, written to AB1, read back and called with thresholds of 5% (default) and 2%; 50 replicates per condition, with 95% Wilson confidence intervals (Wilson, 1927) in Supplementary Table S2. False positives are calls at the 299 unmodified positions.

Demo samples. Three samples were simulated with Badread v0.4.2 (Wick, 2019) from public references: barcode01 from a 16S rRNA gene of E. coli K-12 MG1655 (NC_000913.3, positions 4,166,659 to 4,168,200) and barcode02 from pUC19 (L09137.2), each with SNPs and indels at set allele fractions, and barcode03 from a segment of phage lambda (J02459.1, positions 20,001 to 23,000) without variants. Five samples use public Nanopore full-length 16S reads of ZymoBIOMICS mock communities: Salmonella enterica (barcode04, barcode06) and Bacillus subtilis (barcode05, barcode07) from run SRR23176515 (Zhang et al., 2023), and Escherichia coli (barcode08) from run SRR24960384 (Lin et al., 2024). Reads were assigned to species with minimap2 v2.31 (Li, 2018) against the 16S sequences published for the ZymoBIOMICS Microbial Community Standard and kept if at least 98.5% (97% for SRR24960384) identical to one 16S copy of the named species; at most 500 reads per sample were drawn at random. This selection removes chimeric reads and reads of related species and may distort the proportions of operon copies. In barcode04 and barcode05, SNPs were edited into a chosen fraction of the reads; the fraction of reads that carry each variant in the final sample is given in Supplementary Table S5. Consensus sequences were built with samtools consensus v1.25 (Danecek et al., 2021) and reads aligned to them with minimap2.

Sanger traces with known genotypes. We used a public data set of Sanger traces from clonal induced pluripotent stem cell lines in which single-nucleotide variants were introduced into SETBP1 by homology-directed repair (HDR) (Shaw and Fear, 2024; licence CC BY 4.0; 26 on-target traces of three amplicons of about 270 bases, with the genotype of each clone at the edited site: heterozygous knock-in, labelled HDR/WT in the data set, or wild type, WT/WT). According to the files’ own metadata the traces come from an Applied Biosystems 3730 instrument with BigDye v3 chemistry and were base-called with KB basecaller v1.4.2.4. Trace names give the variant group (PATH2, PATH3 or VUS2 for the three edited sites; WT for wild-type clones) and the clone; variant names are those of the data set. The edited site was located in each read from the allele sequences in the data set’s sample sheet. Calls at any other position were counted as false, since a clonal line is expected to be homozygous there; positions called in several clones were tabulated to look for heterozygous sites of the parental line. For control-enhanced calling, each trace was called against a wild-type trace of another clone for the same amplicon and strand: the first such clone in the sample sheet, and, as a check, every such clone in turn. The read core excludes the first 60 and last 30 base calls. These limits and the higher thresholds were explored on these same 26 traces and are therefore descriptive. To test them on other data, the same settings were applied unchanged to the data set’s 42 traces of 15 predicted off-target loci (366 to 692 bases; no edits reported; four sites covered by one amplicon were counted as one locus), each called without a control and against the same locus in another clone. As a baseline, base calls with a basecaller quality value below 20 were flagged. Intervals are 95% Wilson confidence intervals (Wilson, 1927). Only public and simulated data were used; no new samples were collected and no ethics approval was required.

Operon-copy truth. The 16S copies of the Salmonella enterica (7 copies) and Bacillus subtilis (10 copies) strains were aligned to each sample consensus; positions at which copies differ should appear as mixed positions with a minor fraction near the share of copies carrying the minor base.

## 3 Results

### 3.1 Chromatogram generation

ab1tools generates an AB1 file from a BAM file and consensus, with allele fractions shown as proportional peak heights (Figure 2). The realism options change peak shape and amplitude (Supplementary Table S1, Figure S1); the written base calls are unaffected because they come from the input frequencies. Generated files open in SnapGene, Chromas, FinchTV and ApE (Davis and Jorgensen, 2022) and are read by Tracy. Insertions and deletions carried by a fraction of the reads do not appear in the generated trace: a sample in which 30% of reads carry a deletion gives a clean trace at that site (Supplementary Table S5b), so a generated chromatogram must not be used to judge the absence of indels.

**Figure 2.**
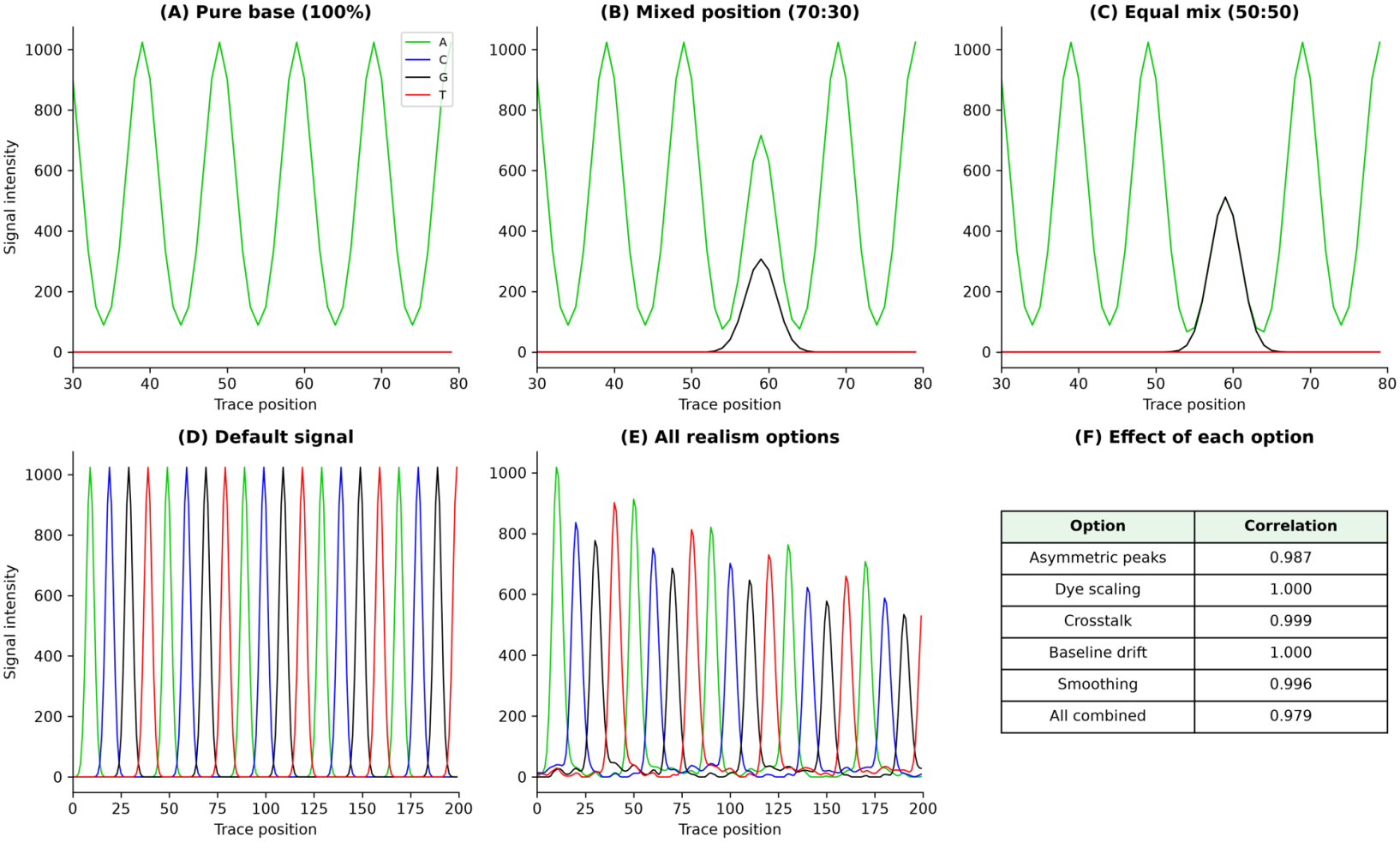
Chromatogram signal simulation. (A) Pure base. (B) Mixed site, 70:30. (C) Mixed site, 50:50. (D) Default signal. (E) The same sequence with all realism options. (F) Pearson correlation of each option’s trace with the default trace on demo sample barcode01, after aligning on the first peak; the measure reflects peak shape and is insensitive to amplitude scaling.

### 3.2 SNP detection

Simulated traces. At the default 5% threshold SDVC detected every SNP from 7% allele fraction at σ = 0 to 10 (at exactly 5%, 7 of 50 replicates at σ = 5), with no false positive at unmodified positions; at σ = 20 the limit was 10% with 8 false positives per 1,000 positions. With a 2% threshold SNPs were detected from 3% at σ ≤ 5 with fewer than 0.1 false positives per 1,000 positions, but the setting is unusable on noisier traces (54 false positives per 1,000 positions at σ = 10 and 693 at σ = 20; Figure 3, Supplementary Table S2). Mean absolute frequency error at default settings and σ = 5 was 0.45 percentage points. With 1 to 10 simultaneous SNPs at 30%, all 380 were detected (Supplementary Table S3). These figures describe the caller on the simulator’s idealised traces and do not transfer to instrument traces (section 3.3).

**Figure 3.**
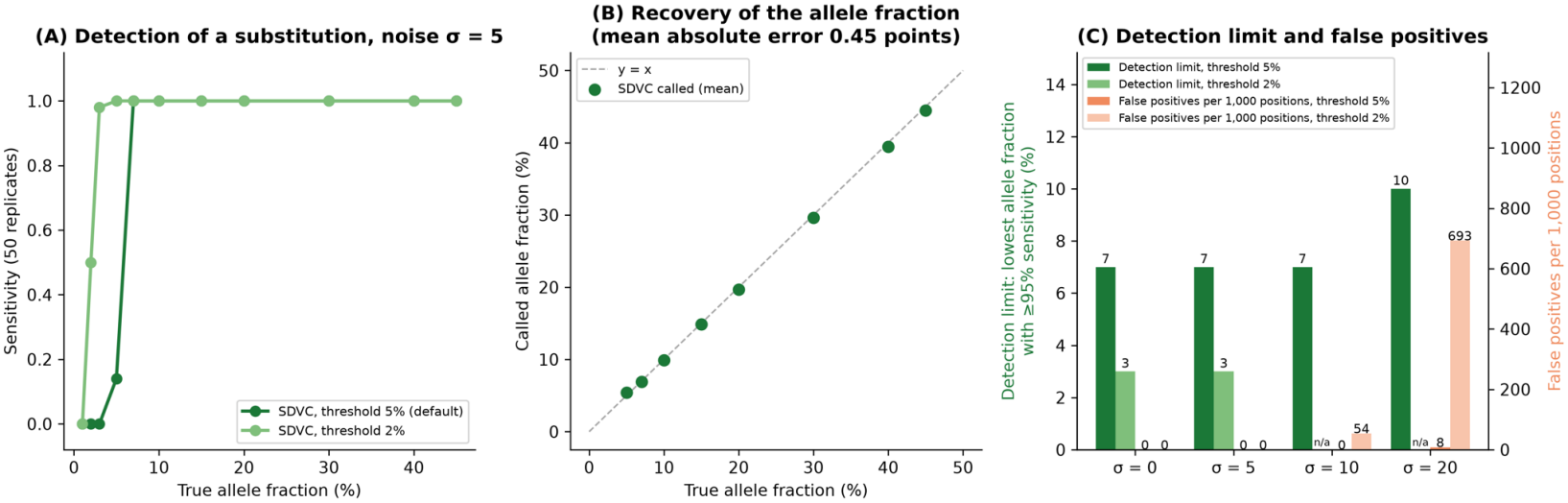
SDVC on simulated AB1 traces (random 300-base sequences, one mixed site in a random context, independent noise, 50 replicates per condition). (A) Sensitivity against true allele fraction at σ = 5 for thresholds of 5% (default) and 2%. (B) Mean called against true fraction (default threshold, σ = 5). (C) Detection limit (lowest fraction with ≥95% sensitivity) and false positives per 1,000 unmodified positions at each noise level; no limit is given where false positives exceed 10 per 1,000.

Generated traces read back. For three samples of public Nanopore reads, SDVC returned from the generated AB1 files all 51 mixed positions that smart mode had found in the pileup (Figure 4B). In the demo samples with known truth it returned 12 of 14 SNPs; the 2 not returned were carried by 2.8% and 4.4% of reads, below the threshold, and no call was made in the simulated samples outside the known sites (Supplementary Figure S2, Table S5). The two samples with edited-in SNPs contain 36 further mixed positions that belong to the reads themselves. Because the traces are written from the pileup frequencies without noise, these are round-trip checks of the writer and of the caller’s arithmetic, not evidence of calling accuracy.

**Figure 4.**
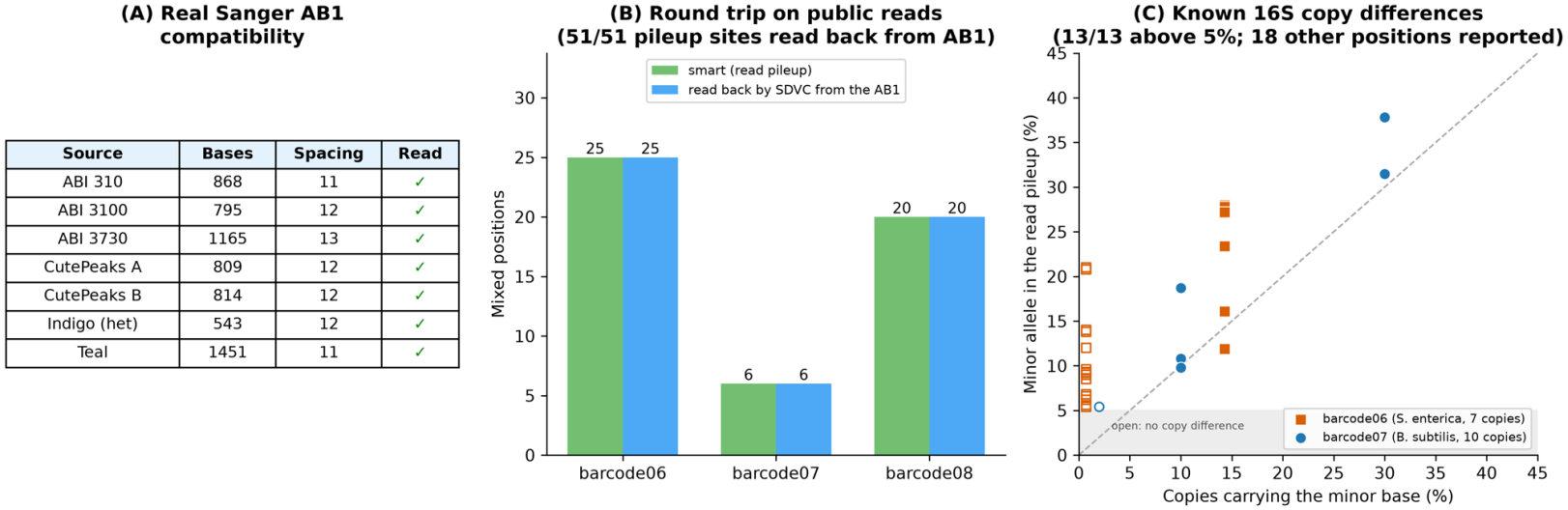
Tests on real data. (A) AB1 files from seven Sanger sources read by ab1tools: base calls and median peak spacing. (B) Round trip on three samples of public Nanopore 16S reads: mixed positions found in the read pileup (green) and read back by SDVC from the generated AB1 (blue). (C) Minor-allele fraction in the read pileup against the share of 16S operon copies carrying the minor base, at the positions where the copies of each strain differ; positions reported in the pileup that match no copy difference are plotted as open symbols at the left (17 in S. enterica, 1 in B. subtilis). The dashed line marks equality and the grey band the 5% reporting threshold.

Pileup frequencies against known operon differences. In the two samples of unedited reads, all 13 positions at which the 16S copies differ (8 in S. enterica, barcode06; 5 in B. subtilis, barcode07) had a minor allele of at least 5% in the read pileup (Figure 4C, Supplementary Table S6). As the expected fractions are 10 to 30%, this is an undemanding test of recall; agreement of the fractions and the absence of other positions are more informative. In B. subtilis the observed fractions were 0.32, 0.38 for 3 of 10 copies and 0.10, 0.11, 0.19 for 1 of 10, and 1 further position was reported. In S. enterica five clustered positions showed about twice the expected fraction, and 17 further positions were reported that match no copy difference, so only 8 of 25 reported positions are explained. Several of the unexplained positions share similar fractions, which suggests a second sequence in part of the reads (a related species, a chimera or an unpublished copy) rather than random error; we did not resolve this. The samples with edited-in SNPs (barcode04, barcode05) come from the same run and give nearly identical fractions, so they are not independent replicates. Reads were selected by identity to the same 16S copies that serve as truth, copy differences that are indels were not considered, and fractions are raw pileup counts.

### 3.3 SNP calling on Sanger traces with known genotypes

In 26 Sanger traces of clonal cell lines (Figure 5, Supplementary Tables S10 to S12), control-free SDVC at default settings called the knock-in variant in all 8 of 8 heterozygous clones (sensitivity interval 0.68 to 1.00), with the correct pair of bases and a median fraction of 45%. Specificity was poor: the edited site was also called in 4 of 18 wild-type clones, at fractions of 5 to 12%, and there were 145 calls per 1,000 bases at other positions, most of them in the first 60 and last 30 bases of the reads (42 per 1,000 in the read core). With the threshold at 20%, all 8 heterozygous calls remained, none at wild-type sites, and 7 calls per 1,000 bases in the core. 30 core positions were called in two or more clones, in wild-type and edited clones alike, with median fractions of 5 to 35%; none was near 50%, so they are more likely position-specific secondary peaks than heterozygous sites of the parental line, although this was not verified. Called against the first wild-type control, SDVC found the variant in 7 of 7 heterozygous clones (interval 0.65 to 1.00; one reverse-strand trace had no control), called none of the 17 wild-type sites, and made 17 other calls per 1,000 bases over whole reads and 1.9 in the read core (8 calls in 4,286 positions). One of these, 9 bases from the edit in a single edited clone, had a fraction of 14%, was absent from the other clones with the same edit and remains unexplained. Over all 119 pairings of a trace with a wild-type control, the variant was found in all 39 heterozygous pairings and in none of the 80 wild-type pairings, with 1.7 other calls per 1,000 core bases (0.0 to 4.1 depending on the control). On the 42 off-target traces (same data set, other loci, no variants known, so false calls only), the unchanged settings gave 2.3 calls per 1,000 core bases with a control (38 in 16,759 positions; 11 over whole reads), but 49 without a control and 21 at the 20% threshold, so the control-free settings did not transfer; these control-free rates are an upper bound, since a few loci were mixed in every clone, as expected of heterozygous positions of the parental line, which cancel only against a control. The simplest baseline did better on the edited site: the instrument’s basecaller wrote a single base at every heterozygous site, but with a quality value of 8 to 18, against 32 to 58 at wild-type sites, so flagging qualities below 20 found all 8 heterozygous sites, no wild-type site and no other core position (27 per 1,000 bases over whole reads), without a control. What SDVC adds on these traces is the identity and fraction of the second base, not detection. All variants were heterozygous, near 50%, from one laboratory, and every control came from the same experiment; lower fractions and controls from other runs were not tested.

**Figure 5.**
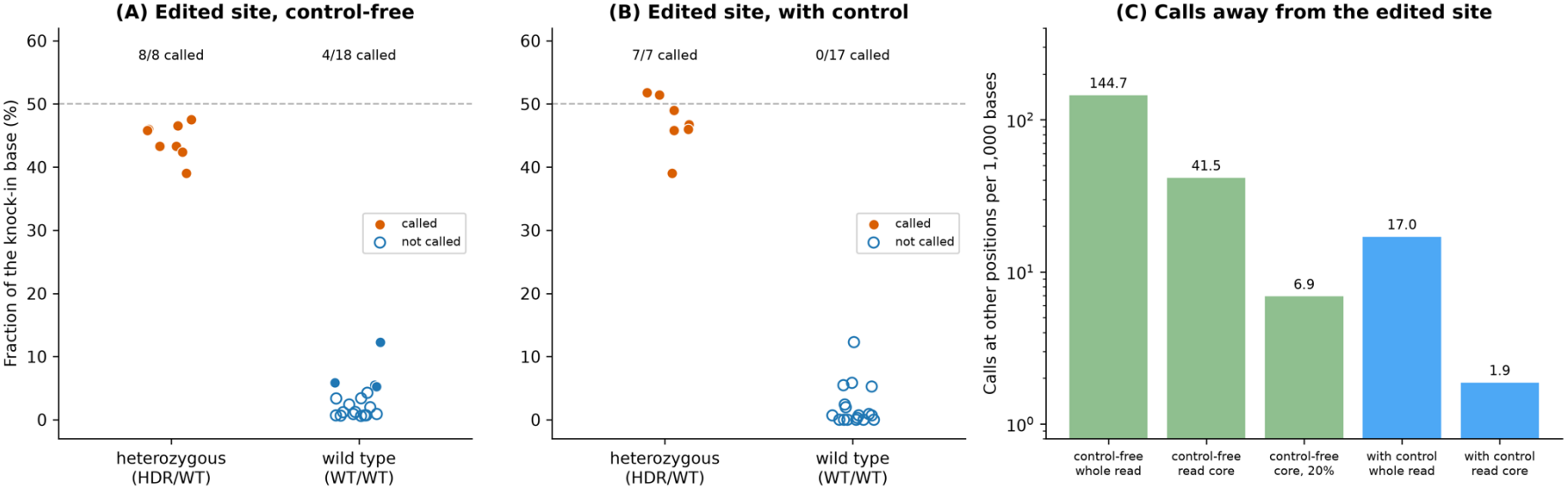
SDVC on Sanger traces of clonal cell lines with known genotypes (Shaw and Fear, 2024). (A) Fraction of the knock-in base at the edited site in heterozygous and wild-type clones, control-free calling; filled symbols were called. (B) The same with a wild-type control read; for wild-type clones the base with the largest excess over the control is shown. (C) Calls at other positions per 1,000 bases (log scale) over whole reads and in the read core, without and with a control.

### 3.4 Indel detection

On simulated traces, built as a mixture of a trace and its shifted copy, the pipeline returned the correct size for all 8 deletions of 1 to 20 bp (Supplementary Table S4); since the trace-decomposition estimator assumes exactly this model, the test is favourable by construction, and insertions were not tested. On the Indigo example file distributed with Tracy (a known 7-bp deletion), the top-ranked result was a 7-bp deletion with 2/3 estimators agreeing (cepstrum and alignment; decomposition gave 4). At default settings the pipeline also reported indels in all 6 other Sanger files, including 1-bp indels with full agreement in 3 files where none is known (Supplementary Table S7). Its specificity on real traces is therefore poor.

### 3.5 Other inputs and further Sanger files

AB1 files from seven Sanger sources (ABI 310, 3100 and 3730 files from the Biopython (Cock et al., 2009) test suite, and four example files distributed with CutePeaks, Tracy and Teal) were read, converted to FASTA and FASTQ, trimmed and plotted without error (Figure 4A). Control-free SDVC called between 32 and 1,243 positions per file (Supplementary Table S7); no genotypes are known for these files, and several are of low quality. The three samples of public Nanopore reads were converted to AB1 (Supplementary Table S5). A small Illumina alignment (NA12878, chromosome 22 excerpt distributed as test data with freebayes) was also converted, without further analysis.

## 4 Discussion

ab1tools fills a practical gap: it writes AB1 files and provides the file operations around them, and it turns aligned NGS reads into chromatograms that can be opened in Sanger viewers, with mixed positions reported from the read pileup. On reads of two strains with known 16S operon sequences, every known copy difference was found in the pileup, together with unexplained positions in one strain. The two trace-based callers are at an earlier stage. On real traces of clonal lines, SDVC found every heterozygous variant and reported its two bases and their fractions, but a threshold on the basecaller’s quality values located the same sites with fewer false flags, and on this data set SDVC’s calls were reasonably specific only with a control read and outside the read ends (about two false calls per 1,000 bases).

For indels, the cepstrum offers a size estimate that does not need a reference; we are not aware of its earlier use on chromatograms. What it adds to alignment of secondary base calls, the established approach (Hill et al., 2014; Rausch et al., 2020), remains to be shown on real traces.

### Limitations

(1) The simulator is idealised (even spacing, equal peak heights, white noise), so detection limits measured on it do not transfer to instrument traces. (2) On instrument traces SDVC was benchmarked on one public data set with heterozygous variants near 50%; lower allele fractions, other instruments and other laboratories were not tested, and control-free calling makes many false calls, mostly at read ends and at recurrent sequence-context positions. (3) Reading generated traces back is a round-trip check, not validation. (4) Control-enhanced calling needs a control read of the same amplicon and strand and was tested only with wild-type clones of the same experiment as controls; the read-core margins and the 20% threshold were chosen on the benchmark traces, and no other tool was run on them. (5) The indel pipeline was tested on simulated deletions and one real sample, and reports indels in traces where none is known. (6)

Generated AB1 files do not represent indels present in the reads, their quality values ignore read depth, and uncovered positions take the consensus base. (7) A chromatogram generated from sequencing reads is a different view of the same data and is not an orthogonal confirmation of a variant. (8) In one of the two strains with operon-copy truth, unexplained additional mixed positions were reported. Accordingly, in ab1tools v2.5 SDVC and control-enhanced calling are labelled beta and indel detection experimental, while file generation, conversion and processing are stable. Future work: benchmarks on defined mixtures at low allele fraction and alongside existing tools, quality-aware masking of read ends, depth-aware quality values, and a simulator calibrated on real traces.

## Acknowledgements

Claude Code (Anthropic), with the models Claude Opus 4.7, Claude Opus 5 and Claude Fable 5.2, was used as an assistant in writing the source code, the documentation and the manuscript text. The web app was installed on its hosting sites with the help of Claude Fable 5.2 and DeepSeek-4.1-flash (DeepSeek). The authors reviewed and verified all content and take full responsibility for it.

## Funding

This study was financed by Shanghai ImmunoBiotech Co., Ltd. and AmpSeq LLC. The authors declare that no external funding was received for this work.

## Competing Interests

Q.L. is employed by Shanghai ImmunoBiotech Co., Ltd.; L.H., K.A. and F.Q. are employed by AmpSeq LLC, a sequencing service provider.

## Author Contributions (CRediT)

Qinghui Li: Conceptualization, Methodology, Software, Validation, Investigation, Data Curation, Writing – Original Draft, Visualization. Libin Huang: Validation, Resources. Kiran Adhikari: Validation, Resources. Feng Qian: Supervision, Writing – Review & Editing, Project Administration.

## Data Availability

ab1tools is available at https://github.com/snailQH/ab1tools (Python, MIT licence), on PyPI (pip install ab1tools) and on Docker Hub (snailqh/ab1tools); the web app is at https://snailqh.github.io/ab1tools/app/, with a mirror for users in Asia at https://nextseq.cn/en/tools/ab1tools; documentation is at https://snailqh.github.io/ab1tools/ and the software is archived at https://doi.org/10.5281/zenodo.24965629. Results were produced with v2.5.4; the current release, v2.6.0, differs from it in the drawing of figures by plot-ab1 and smart and adds the web app. Files named v2.4.0 refer to the version of the demo data set. The repository includes the demo data, built from simulated reads and from downsampled public reads (NCBI SRA runs SRR23176515, BioProject PRJNA925180, and SRR24960384, BioProject PRJNA974480), with the known variants. The Sanger traces with known genotypes are available at https://doi.org/10.5281/zenodo.13756482. Benchmark scripts are in the repository’s benchmarks folder. Supplementary data are available with this article.

## Notes

https://doi.org/10.5281/zenodo.24965629

